# Impacts of intrinsic, extrinsic, and timing factors on size and growth rates in three sympatric salmonids

**DOI:** 10.64898/2026.12.22.776038

**Authors:** Heather D. Penney, Lucas Warner, Craig F. Purchase

## Abstract

Intrinsic and extrinsic factors combined with hatch timing contribute to variation in early life history; however, their relative importance is often poorly understood. Hatch size is a function of maternal investment and hatch time and is an early indicator of competitive ability and subsequent survival in salmonids. This study had two objectives: 1) test whether the magnitude of species differences in hatch time, growth rate and subsequent late spring body size are greater than: a) within-species differences caused by maternal diet variation from freshwater or marine feeding (intrinsic) and b) within-species differences from different parts of the watershed (extrinsic); and 2) we test the prediction that late hatchers (individual differences) grow faster than early hatchers to compensate for a shorter growing season. Young of the year salmonids (Atlantic salmon, brown trout, and brook trout) were collected from Renews River in Newfoundland, Canada in June and September. We compared body size at capture, hatch time, and growth rate among species and river sections. We could not address objective 1a) because unexpectedly there was almost no intra-specific variability in maternal life history strategies in this watershed. However, there were differences in size at the end of the growing season and hatch dates among river sections. We found no relationship between size and age in any of the species, and there was a strong relationship between hatch date and growth rate. Therefore, we suggest that increased growth rate in younger fish may be an adaptation to compensate for a shorter growing season.

**Statement of Significance:** This study demonstrates that growth rates differ with hatch phenology, where later hatchers grew faster than earlier hatchers. This pattern of growth compensation was first described in our previous work (Penney et al. 2022). The present study provides evidence for the generality of this pattern in three sympatric salmonid species. By disentangling the relative influences of intrinsic factors, environmental conditions, and hatch timing on growth, our findings provide insight into mechanisms shaping early-life variation in freshwater fishes. These results have implications for understanding individual performance, recruitment dynamics, and population structure. We believe these results will be of broad interest to readers because they contribute to understanding how developmental timing influences growth and fitness in ecologically and economically important fish species.

## INTRODUCTION

When coexisting species have overlapping habitat or resource requirements, competition amongst them can have lasting impacts on fitness. Adaptations which allow individuals to reduce interspecific competition include niche segregation of food resources (Syrjänen et al., 2011; Vontobel et al., 2026), breeding/ontogenetic timing (Sachet et al., 2009; Werner & Gilliam, 1984), or space (Berg et al., 2014; Harwood et al., 2002; Heggenes & Saltveit, 2007; Mäki-Petäys et al., 2004; Young, 2004). Yet how species segregation changes with ontogeny is often unknown, and generalizations may be problematic (however, see: Sánchez-Hernández et al. 2022; Kumai et al. 2023; Loutrage et al. 2024). Across a lifespan, characteristics of early life stages are typically the least understood. We do know that conditions early in life influence phenotypic trajectory and have carry over effects on overall life history (Clarke et al., 2016; Louhi et al., 2023; Schlichting & Pigliucci, 1998; Taborsky, 2006). For example, early body size affects competitive ability (Johnsson et al., 1999; Skoglund et al., 2012), which has an additive, reciprocal, positive impact by contributing to fast growth (Goodrich & Clark, 2023; Metcalfe, 1986) thus producing a subsequently large body size (Huntingford et al., 1990). Early life history traits are a function of maternal contributions (intrinsic), the environment (extrinsic), and timing (intrinsic and extrinsic influences), but their relative importance (Martin et al., 2013), and how they influence species coexistence is unclear.

Intrinsic factors have a large impact on early development, but there can be a great deal of variation among individuals, populations, and species. It is assumed that there is considerable interspecific variation in maternal contributions. However, in some cases intraspecific variation can be greater than variation among species, particularly when there are differences in maternal life history (Berejikian et al., 2014), size (Gagliano & McCormick, 2007), age (Jeuthe et al., 2013), or diet (Gehman & Bingham, 2010). Maternal contributions impact several important aspects of early life history through spawning location (Franssen et al., 2013; Gauthey et al., 2015), yolk quality (Blount, 2004; A. C. Brown et al., 2013), hatch or birth timing (Fagundes et al., 2015), offspring body size (Pepin, 1991; Pess et al., 2011), and parental care (Klug & Bonsall, 2009). All of which can affect growth, development, and likelihood of survival. However, such intrinsic factors do not act in isolation and interact with extrinsic forces.

Extrinsic factors are major contributors to intra- and interspecific variation by directly impacting metabolism (e.g., Enders and Boisclair 2016), yolk conversion efficiency (e.g., Brown et al. 2011), and behaviour (Biro et al., 2004; Leduc et al., 2009; A. M. Morgan & O’Sullivan, 2023). Important interrelated extrinsic influences include abiotic factors such as temperature (Benjamin et al., 2013; Crisp, 1981) and biotic factors such as intra- and interspecific interactions (e.g., predator-prey dynamics or competition; (Briga et al., 2017; Christy, 2003; Jones et al., 2003; Lovén Wallerius et al., 2022; S. G. Morgan & Christy, 1997; Skoglund et al., 2011, 2012). The relative influence of extrinsic factors on development varies among individuals, populations, and species, which makes it difficult to tease out relative contributions to life history. Co-existence of related species is thus predicted to be environmentally context dependent (extrinsic) and influenced by intraspecific variation (intrinsic).

Both intrinsic and extrinsic factors act in concert with life history timing to create an integrated phenotype (Pigliucci, 2003; West-Eberhard, 2003), which is subject to selection. Specifically, intrinsic and extrinsic factors vary through space and time and affect growth (Michaud et al., 2010), survival (Pess et al., 2011), and reproduction (Varpe et al., 2007). Previous work has shown that hatch time can affect growth rate where individuals that hatch later grow faster than early hatchers even after taking into consideration differences in abiotic conditions (e.g., warmer temperatures later in the season), which is hypothesized to be an adaption to a shorter growing season for late hatchers (Honji et al., 2026; Orizaola et al., 2016; Penney et al., 2022). Body size is a strong predictor of competitive ability (Johnsson et al., 1999), and subsequent survival (Pepin, 1991; Pess et al., 2011). For example, breeding and developmental timing directly impact hatch or birth timing and thus determine conditions newborns experience such as temperature and food availability. Since early life history stages are often the most vulnerable to sub-optimal conditions and predation, reproductive timing is likely a key driver of species co-existence but is poorly understood. The relative strengths of this three-way input of intrinsic factors, extrinsic factors and timing on phenotypic expression have not been addressed to our knowledge in the context of competing species.

One way to address questions regarding differences in early life history in coexisting species is to examine similar species that do not occur naturally together. Human introductions have facilitated the movement of many species. By examining interactions between native and non-native species, we can see how competition shapes early life history without long time periods of co-evolution, assuming that there has been insufficient time for local adaptation. Fish, especially salmonids, are good for these comparisons due to high degrees of variability and plasticity in life history (e.g., anadromy versus residency), historical records of stocking efforts, and human propensity to stock them around the world. We examined interactions between two native salmonid species (Atlantic salmon, *Salmo salar* and brook trout, *Salvelinus fontinalis*) and one invasive (but naturalized) species (brown trout, *Salmo trutta*). Atlantic salmon overlap naturally with brook trout in North America, and brown trout in Eurasia. All three species now occur together in both places because brown trout were introduced to North America (Hustins, 2007; Scott & Crossman, 1964) and brook trout were introduced to Europe (Holčik, 1991) in the 1800s and have since become naturalized.

A great deal of research has been conducted on interactions among Atlantic salmon, brown trout, and brook trout. However, most studies focus on interactions between pairs of species rather than examining relationships among all three. In Europe, brook trout have been shown to displace brown trout from habitats (Holčik, 1991), and conversely in North America brown trout can displace both Atlantic salmon and brook trout (Gibson and Cunjak, 1986). When all three species occur sympatrically, it creates an opportunity to compare life histories within and among species. Early size impacts competitive ability which subsequently affects habitat use and the establishment and maintenance of feeding territories (Johnsson et al., 1999). For example, in Europe larger Atlantic salmon cause smaller brown trout to choose shallower, sub-optimal habitats (interspecific competition; Berg et al. 2014). In another study, larger brown trout fry were more successful (i.e., had more food in their stomachs) after they established feeding territories, and significantly smaller fish could not compete and moved downstream from the natal site (intraspecific competition; Skoglund and Barlaup 2006). Additionally, it seems that individuals that established territories obtain a prior residence advantage where they are more likely to maintain a territory than be displaced from it (O’Connor et al., 2000), which may make earlier emergence important despite risking poor environmental conditions (Armstrong & Nislow, 2006). Therefore, early interactions can have lasting, additive impacts through intra- and inter-specific competition and subsequent likelihood of survival and growth.

All three species of interest in this study have substantial intra-specific variation in life history, including being facultative ocean migrators (anadromy). Anadromy can confer large benefits to the mother through quantity and quality of her diet. On average, females that go to sea are larger than residents at sexual maturity (Gross, 1987), and subsequently have larger and/or more offspring (Hendry et al., 2004). However, there is a trade off because there is a much higher risk of predation in the marine environment (Hendry et al., 2004). It follows that the differences in parental life history can impact intrinsic factors that fish will experience during early life, so we cannot ignore the potential importance that intra-specific variation in life history will have on offspring. Early development is affected by a combination of intrinsic and extrinsic factors that interact with timing to produce particular phenotypes.

This study had two objectives: 1) as size is a key influence on competitive ability, we test whether the magnitude of species differences in hatch time, growth rate and subsequent late spring body size are greater than: a) within-species differences caused by maternal diet variation from freshwater or marine feeding (intrinsic) and b) within-species differences from different parts of the watershed (extrinsic); and 2) assuming large body size is advantageous and given that development timing is a key component (intrinsic and extrinsic interaction), we test the prediction that late hatchers (individual differences) grow faster than early hatchers to compensate for a shorter growing season as was found in two salmonid species (brook trout and Arctic charr – *Salvelinus alpinus*) in Penney et al. (2022).

## MATERIALS AND METHODS

### Study site and fish collection

Breeding populations of Atlantic salmon, brown trout, and brook trout are present at our study site in Renews River in Newfoundland, Canada (46**°**55’N, 52**°**56’W; see Figure 1), which makes this an ideal system to address our hypotheses. The three species overlap in occurrence within the watershed but the recreational fishery focuses on brook trout in ponds, Atlantic salmon in the river, and brown trout in the estuary (Warner et al., 2015). The maps (Figure 1) were created in ArcGIS using World Street Map as the base map (ESRI, 2026), and FAL Land cover Newfoundland (Government of Newfoundland and Labrador, 2026).

**Figure 1.**
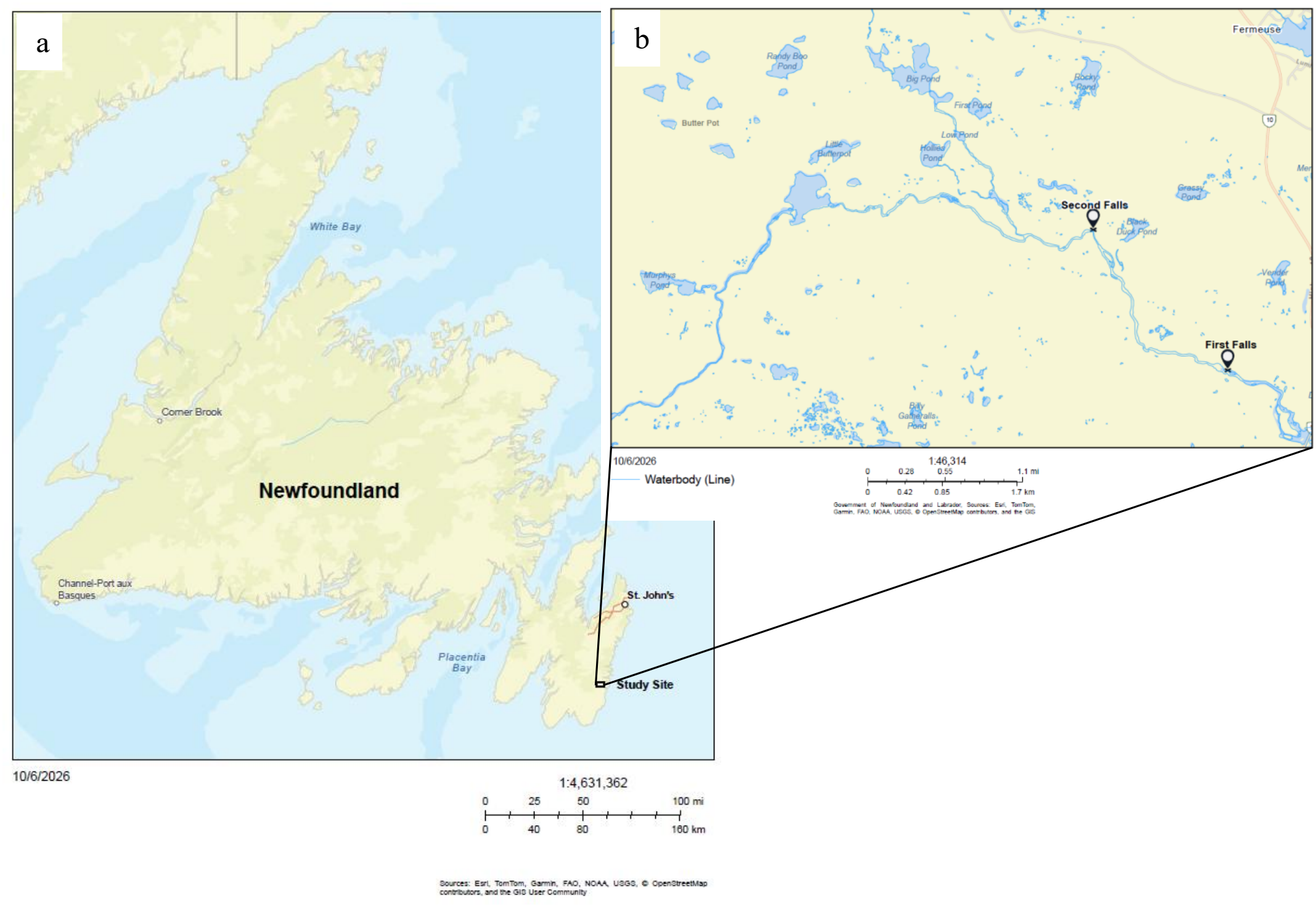
A) Map of the island of Newfoundland with the study site indicated. B) Map of the Renews River with first and second falls indicated. Basemap was World Street Map through ESRI, river data was from Government of Newfoundland and Labrador.

Young of the year salmonids were collected (Atlantic salmon *n=*325; brown trout *n=*227; and brook trout *n=*153) using a Smith-Root LR24 backpack electrofisher from 16 sampling sites in a 10 km reach (DFO collection permits: NL-749-08, NL-147-09, NL-187-10). The river has two waterfalls ∼1.6 and ∼6.2 km from salt water (named First Falls and Second Falls), which are partial barriers to fish movement. For sampling and analyses purposes the 10 km reach of the watershed was divided into three sections: downstream of First Falls (DS), midstream between First and Second Falls (MS), and upstream of Second Falls (US). Each section was sampled during two one-week time periods: after spring ice melt when fry had emerged (June 2009; *n*=338), and near the end of the growing season (September 2009; *n*=367; Table 1). The recorded numbers of captured fish (Table 1) conservatively bias impressions of relative abundance among species in a given area because we collected a maximum of 30 individuals per species per river section, and if subsequent fish were captured they were released while we continued to fish the other species. Post-capture, retained fish were euthanized using an overdose of clove oil in accordance with Memorial University of Newfoundland’s Animal Care Committee (Protocol: 09-01-CP).

**Table 1.** Descriptive statistics for each sampling month for Atlantic salmon (*Salmo salar*), brown trout (*Salmo trutta*) and brook trout (*Salvelinus fontinalis*) in the three river sections. Included are the percent of young of the year that are from resident (non-anadromous) mothers, mean length, and mean dry weight, and also mean hatch date, age (on June 15^th^), and growth rate for June samples (N= sample size, %Res= percent of embryos that came from resident mothers, SD= standard deviation). Note: SD is the same for age and hatch date so was only reported for age. Note: NA is not applicable.

| Time | Species | Section | N | % Res | Length<br>(mean ±SD) | Dry weight<br>(mean ±SD) | N | Hatch date<br>(mean) | Age<br>(mean±SD) | Growth rate |
|---|---|---|---|---|---|---|---|---|---|---|
| June | *Salmo salar* | Upstream | 30 | 13.3 | 31.7±2.4 | 0.053±0.016 | 8 | Mar 28 | 78.3±13.7 | 0.14±0.04 |
|  |  | Midstream | 30 | 0.0 | 32.7±2.1 | 0.058±0.017 | 18 | Mar 31 | 75.7±18.0 | 0.17±0.04 |
|  |  | Downstream | 30 | 0.0 | 36.0±3.5 | 0.086±0.030 | 18 | Mar 30 | 76.3±12.0 | 0.20±0.05 |
|  |  | Combined | 90 | 4.44 | 33.4±3.3 | 0.066±0.026 | 44 | Mar 30 | 76.9±15.0 | 0.16±0.04 |
|  | *Salmo trutta* | Upstream | 1 | 0.0 | 38.1 | 0.095 | 0 | NA | NA | NA |
|  |  | Midstream | 30 | 3.3 | 33.5±4.0 | 0.071±0.030 | 14 | Apr 8 | 67.5±14.4 | 0.19±0.07 |
|  |  | Downstream | 30 | 0.0 | 34.0±3.5 | 0.071±0.025 | 17 | Apr 14 | 61.8±13.2 | 0.23±0.05 |
|  |  | Combined | 61 | 1.64 | 34.8±4.8 | 0.071±0.027 | 31 | Apr 11 | 64.4±13.9 | 0.21±0.06 |
|  | *Salvelinus fontinalis* | Upstream | 30 | 83.3 | 34.4±4.6 | 0.070±0.035 | 19 | Mar 25 | 81.5±15.5 | 0.20±0.08 |
|  |  | Midstream | 30 | 80.0 | 34.9±5.2 | 0.074±0.043 | 15 | Apr 3 | 72.4±16.7 | 0.22±0.09 |
|  |  | Downstream | 3 | 100.0 | 37.8±3.0 | 0.091±0.027 | 0 | NA | NA | NA |
|  |  | Combined | 63 | 82.5 | 33.8±3.7 | 0.073±0.039 | 34 | Mar 29 | 77.5±16.4 | 0.21±0.08 |
|  | *Species combined* | Upstream | 61 |  | 33.1±3.6 | 0.062±0.029 | 37 | Mar 30 | 80.0±14.5 | 0.17±0.07 |
|  |  | Midstream | 90 |  | 33.7±4.0 | 0.068±0.032 | 47 | Apr 3 | 72.2±16.6 | 0.19±0.06 |
|  |  | Downstream | 63 |  | 35.1±3.9 | 0.079±0.028 | 25 | Apr 9 | 66.5±14.4 | 0.22±0.07 |
| Sept | *Salmo salar* | Upstream | 30 | 3.3 | 44.6±4.4 | 0.20±0.07 |  |  |  |  |
|  |  | Midstream | 30 | 0.0 | 50.2±7.8 | 0.30±0.14 |  |  |  |  |
|  |  | Downstream | 30 | 0.0 | 53.3±6.3 | 0.35±0.13 |  |  |  |  |
|  |  | Combined | 90 | 2.2 | 49.4±7.2 | 0.28±0.13 |  |  |  |  |
|  | *Salmo trutta* | Upstream | 17 | 5.9 | 46.3±3.8 | 0.23±0.10 |  |  |  |  |
|  |  | Midstream | 30 | 0.0 | 51.0±6.1 | 0.27±0.13 |  |  |  |  |
|  |  | Downstream | 30 | 0.0 | 52.8±3.8 | 0.30±0.07 |  |  |  |  |
|  |  | Combined | 77 | 1.3 | 50.7±5.4 | 0.26±0.09 |  |  |  |  |
|  | *Salvelinus fontinalis* | Upstream | 30 | 66.7 | 48.7±6.6 | 0.20±0.05 |  |  |  |  |
|  |  | Midstream | 12 | 100.0 | 51.3±6.7 | 0.27±0.10 |  |  |  |  |
|  |  | Downstream | 4 | 50.0 | 52.5±4.0 | 0.30±0.09 |  |  |  |  |
|  |  | Combined | 46 | 73.9 | 49.7±6.5 | 0.25±0.11 |  |  |  |  |
|  | *Species combined* | Upstream | 77 |  | 46.6±5.5 | 0.21±0.08 |  |  |  |  |
|  |  | Midstream | 72 |  | 50.7±6.8 | 0.28±0.12 |  |  |  |  |
|  |  | Downstream | 64 |  | 53.0±5.1 | 0.32±0.11 |  |  |  |  |

### Fish metrics

Sagittal otoliths were extracted from each fish, cleaned, and allowed to dry. A subset of otoliths were used for microchemistry to determine the mother’s life history (anadromous or resident), and another subset of the otoliths were used for aging (see below).

#### Determining anadromy versus residency from otolith microchemistry

Transgenerational anadromy signatures can also be detected using otoliths. The source of elements in the otolith core is from the individual’s mother by way of the yolk sac. Thus, influences from the maternally associated environment (in this case fresh or saltwater) are transferred to the offspring via its yolk (Volk et al., 2000). Otoliths are assumed (Veinott et al., 2014) to be a closed system, from the time eggs are spawned until they hatch (i.e., the otolith core is not influenced by freshwater chemistry post emergence); therefore, they can be used to identify individuals as the offspring of an anadromous or resident female (Kalish, 1990; Rieman et al., 1994).

The clean otoliths were attached, sulcus side down, to glass slides using two-sided tape and stored in sealed polypropylene containers. The otoliths were randomly arranged on the slides to ensure that analyses were un-biased with respect to the site or date they were collected. A total of 420 individuals were selected for otolith chemistry, which included up to 30 random fish (if captured) from each species, from each river section, from each sampling event (June & September).

Otoliths were analyzed using laser ablation inductively coupled plasma-mass spectrometry (LA-ICP-MS). Concentrations of strontium (Sr) 88 were determined using a Finnigan ELEMENT XR high resolution double focusing magnetic sector inductively coupled plasma mass spectrometer (HR-ICPMS) coupled to a GEOLAS 193 nm excimer laser system. A helium flow rate of 0.9 to 1.0 l/min was used to carry ablated material from the ablation cell to the ICP, with an additional 0.75 l/min argon make up gas added after the ablation cell. Stationary laser spots were used. A 60 μm laser beam was stationed over the otolith to produce depth profiles; from the top surface of the otolith into and through the otolith core. Laser energy was 3 J/cm^2^ and the laser repetition rate was 10 Hz. Time resolved intensity data were acquired by peak-jumping in a combination of pulse-counting and analogue modes, depending on signal strength, with one point measured per mass peak. Approximately 30 seconds of gas background data were collected prior to each laser ablation of both standards and unknowns.

To determine the Sr concentration in the otoliths, a data acquisition methodology of an analytical sequence of two analyses of the NIST 612 standard and one analysis of MACS1 reference material with analyses of up to 14 unknown otoliths, closing with a repetition of the same standards, was used. The NIST 612 standard was used to correct for instrument drift and changes in daily tuning. The MACS1 reference material has a similar matrix to the otoliths and was treated as an unknown. These data were acquired to allow the monitoring of accuracy and precision of the technique in general. Data were reduced using Memorial University’s in-house CONVERT and LAMTRACE spreadsheet programs, which employ procedures described by Longerich et al. (1996).

To test whether a laser drilling method could detect an increased Sr signal in YOY otoliths from anadromous fish, brown trout with a known migratory history were analyzed. Young of the year brown trout from one female of known anadromous origin (*n* = 15) and one female of known resident origin (*n* = 15), were reared under controlled conditions at Memorial University’s Ocean Sciences Centre. To ensure that the entire otolith was core material, fish were euthanized immediately following emergence and prior to any feeding activities, then stored at -10**°**C (Veinott et al., 2014). Otoliths were extracted and mounted on glass sides using the same methodology that was used with 15 YOY fish collected from the Renews River and described above. A fixed ablation signal interval of 30-90 microns depth was selected for determining the mean Sr concentration in each individual. This interval ensured there would be no contamination from the otolith surface or from the glue on the two-sided tape. Testing for a transgenerational Sr signal in the Renews River YOY otoliths required comparing the otolith core chemistry to typical resident or freshwater otolith chemistry. The expected location (i.e., depth) of the core in the Renews otoliths was estimated based on the size of the otoliths reared under controlled conditions as well as the difference in size of the otoliths collected in Renews River in June and September. Once a core depth was estimated for the Renews sample a fixed ablation signal interval of 30-80 microns depth and 75-125 microns depth, was selected as the core for the June and September collections respectively. To assign individuals as offspring of an anadromous or resident mother, a known otolith Sr concentration for individuals that are resident to the Renews River was needed. Having already established the depth necessary to reach the otolith core, a fixed ablation signal interval of 6-12 microns depth was selected from 15 fish (chosen randomly) from each species captured in September. The ablation signal interval was selected from within the otolith edge to avoid contamination from the otolith surface and to ensure that no core material was included. Individuals captured in September were chosen in order to ensure adequate depth of freshwater growth. The average Sr concentration for each of the 15 fish was used to create a signal of ‘’known” freshwater residence to the Renews River. This signal (*n*=15) was then used to compare to the core of each fish of unknown origin.

#### Water Sampling

To confirm that the transgenerational Sr signal was not influenced by water chemistry within the watershed, water samples were collected in June 2009 from eight of the 16 electrofishing sites using trace clean plastic containers. Each container was rinsed three times before the sample was collected and nitrile gloves were worn to prevent contamination. Samples were acidified on site with 2ml of nitric acid (Veinott et al., 2012; Veinott & Porter, 2005) and kept cool (4°C) for transport to the laboratory. Samples were analysed by inductively coupled plasma-mass spectrometry (ICP-MS) and Sr:Ca ratios were determined.

#### Incidence of Anadromy

Using the control fish, the success of using a laser drilling method to detect a transgenerational Sr signal in the YOY otoliths of offspring from anadromous and resident females was determined using ANOVA ([Sr88] Family), where 15 siblings provided the independent observations. A transgenerational Sr signal in the otoliths of offspring from anadromous and resident fish captured from the Renews River sampling sites was determined using an ANOVA ([Sr88] ∼ Individual). Analyses were completed for individuals of each species (Atlantic salmon, brook charr and brown trout) in each sampling event (post emergence and end of growing season) in each river section (OS, MS and US). Tukey post-hoc analyses were used to identify individuals statistically different from the “known” Renews River resident Sr signal. Individuals were assumed to be offspring of an anadromous mother if the Sr signal was significantly greater (p < 0.05) than the "known" Renews River freshwater resident Sr signal, and offspring of a resident mother if the concentration was not significantly different.

#### Aging

Salmonids deposit daily calcium carbonate rings which can be used to age fish (see Radtke 1989, 1996, and Adams et al. 1992 for methods). Otoliths form checks in the form of a thicker ring, due to stress, lack of food, environmental changes, hatch, and emergence from the gravel nest. During times of stress growth slows or stops, which makes two rings appear together and they form the check (Adams et al., 1992). Hatch date can be determined by counting the number of daily rings from the hatch check and back-calculating from capture date. Hatch and emergence has previously been inferred in wild fishes (Fitzgerald et al., 2021; Penney et al., 2022). When analyzing age, we used a back-corrected age to the date of first capture to compare fish on the same day (June 15^th^).

Due to a decline in accuracy in daily aging of older fish (Campana & Neilson, 1985) we aged available otoliths from the June (post-emergence) but not the September sampling period (end of the growing season). Otoliths were mounted on a glass slide and polished using 30 and 3 μm lapping film. Otoliths were photographed under oil immersion using a compound microscope at 100x magnification. To make ring visualizations easier, each photograph was adjusted using Photoshop (cropped, grey-scaled, colour range adjustments). There were originally 214 fish in the June sample, of those some otoliths were lost due to cracking or human error, and some were used in the microchemistry analysis (see above), therefore we daily aged 110 individuals (Atlantic salmon *n*=44; brown trout *n*=32; and brook trout *n*=34). Each otolith was assigned a blind code and read without knowledge of species or river section. All otoliths were aged by the same reader (HDP). A random subset of 30 otoliths (27.5%) was aged twice to get a precision estimate based on coefficient of variation (CV) which provided an estimate of repeatability. A review found that a CV of less than 7.6% is generally acceptable for aging studies (Campana, 2001). The aging precision estimate for this study was 4.5%. We determined an average daily growth rate (mm/day) for the fish with the following calculation:

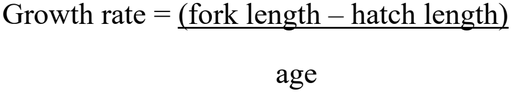

For simplicity brook trout hatch length was estimated to be 18 mm based on hatch size of another population in the region (Penney et al., 2018). Atlantic salmon and brown trout were estimated to be 20 mm based on other work on embryonic development at 4°C (Peterson *et al*., 1977). Work on Atlantic salmon otoliths has shown that the relationship between otolith size at hatch and body length at hatch can vary by ∼2 mm (Meekan et al., 1998) therefore obtaining precise estimates of fish length based on otolith size is difficult. For a sensitivity analysis, we ran the models on the growth rate with ±2 mm of their assumed hatch size and found only very minor differences in the p values, and it did not change the conclusions. We acknowledge the major assumption that there was no inter-individual variation in hatch size considered here, though we know that there is a relationship between egg size and hatch size, and that can vary among individuals (e.g., Einum and Fleming, 1999).

### Data analyses and statistics

Unfortunately, there was not enough intraspecific variation in maternal life history strategies (Table 1) to determine whether within-species differences were caused by maternal diet (objective 1a). Therefore, the statistics below only address how extrinsic factors affect hatch time, juvenile body size, and growth rate (objective 1b) and how growth rate depends on hatch time (objective 2).

#### General approach

All statistics were performed in R version 4.6.1 (R Development Core Team, 2026) using packages car, ggpmisc, lme4, lubridate, and raster, and all graphs were created using ggplot2. For all tests significance was set at α = 0.05, and model residuals were examined to ensure that assumptions were not violated. Statistics were performed on model 1 for each dependent variable (DV): size (fork length and dry weight), hatch date (using age as a proxy), and growth rate (average).

#### Main model

We used the same model (model 1) for the statistics on each dependent variable for objective 1b.

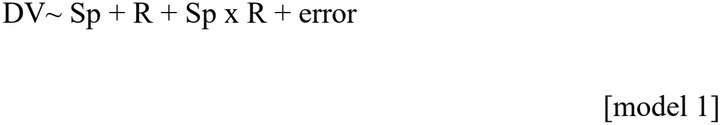

Where DV is each dependent variable, and species (Sp), river section (R), and their interaction are the explanatory variables. We conducted an Analysis of Variance (ANOVA, Type II, in the ‘car’ package in R v.3.3.3) on fork length and dry weight for June and September separately. Data from June and September were analyzed in separate models because during data exploration when month was included it was significant (p<0.00001) in the 2-way interactions with both species and river section. Therefore, the decision was made to split the data apart to draw conclusions about body size among species and river sections. Only the June fish were aged, therefore we conducted an ANOVA on hatch date (using age at capture as a proxy in the model) and growth rate in post-emergence fish. We completed Tukey tests to compare 1) among species; 2) among river section; and 3) among species across river sections.

To test the hypothesis that late hatchers grow faster than early hatchers to compensate for a shorter growing season (objective 2) we conducted linear regressions for each species (combined river sections) and river section (combined species) to determine if there was a relationship between age (hatch date) and: 1) fork length; and 2) growth rate.

## RESULTS

### Residency and anadromy

We determined through microchemistry analysis that in this watershed almost all the Atlantic salmon (99.97%) and brown trout (98.55%) came from anadromous mothers, and most brook trout (78.89%) came from resident mothers. Intrinsic comparisons based on variation in maternal diet within species were therefore not possible.

### Size at capture

For post-emergent fish (June; Table 1) there were significant body size differences in fork length and dry weight among species and river sections, but neither of the interactions were significant (Table 2). There were minor differences in length and weight (pooling river section) among Atlantic salmon, brown trout, and brook trout (Table 1), where brown trout were the longest and brook trout were the heaviest. When pooling across species, fish tended to get longer and heavier as we move from upstream to midstream to downstream (Table 1, Figure 2). The paired Tukey tests showed these results were significant for length (upstream compared to downstream: p=0.013) and weight (upstream compared to downstream: p=0.006; and upstream compared to midstream p=0.06).

**Figure 2.**
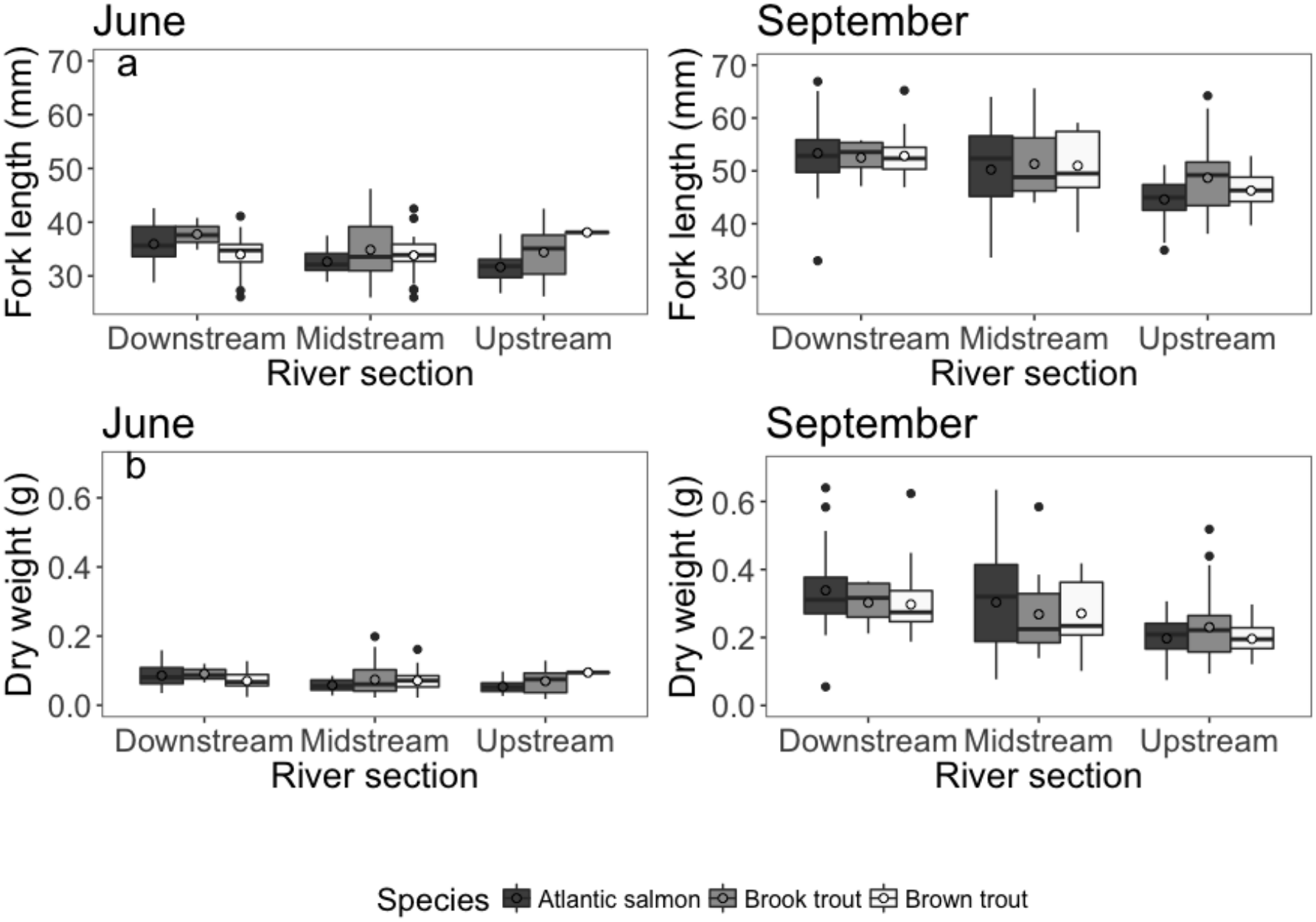
A) Fork length (mm); and B) dry weight (g) among river sections and species in June and September. The box plot represents the interquartile range (IQR, 25 and 75%), and the horizontal line represents the median value for fork length. Open circle represents the mean. Whiskers represent the next quartile (1.5 x IQR).

**Table 2.** Results of ANOVAs for fork length (FL) and dry weight (DW) for June and September and the ANOVAs for hatch date (HD; using age as a proxy) and growth rate (GR). All tests had the same main effects: river section (RS), and species (SP), and their interaction.

| Month | Dependent variable | Main effects | F-value | df | p |  |
|---|---|---|---|---|---|---|
| June | FL | SP | 6.39 | 2,205 | 0.002 | ** |
|  |  | RS | 8.63 | 2,205 | 0.0003 | *** |
|  |  | SP*RS | 2.01 | 4,205 | 0.09 |  |
|  | DW | SP | 3.26 | 2,204 | 0.04 | * |
|  |  | RS | 7.26 | 2,204 | 0.0009 | *** |
|  |  | SP*RS | 2.34 | 4,204 | 0.06 |  |
|  | HD | SP | 3.02 | 2,102 | 0.05 |  |
|  |  | RS | 1.34 | 2,102 | 0.27 |  |
|  |  | SP*RS | 0.86 | 2,102 | 0.43 |  |
|  | GR | SP | 7.33 | 2,102 | 0.001 | * |
|  |  | RS | 3.94 | 2,102 | 0.02 | * |
|  |  | SP*RS | 0.09 | 2,102 | 0.91 |  |
| Sept | FL | SP | 2.36 | 2,204 | 0.10 |  |
|  |  | RS | 23.88 | 2,204 | <0.00001 | *** |
|  |  | SP*RS | 0.79 | 4,204 | 0.53 |  |
|  | DW | SP | 1.89 | 2,204 | 0.15 |  |
|  |  | RS | 21.19 | 2,204 | <0.00001 | *** |
|  |  | SP*RS | 0.98 | 4,204 | 0.42 |  |

Note: \* p<0.05 \*\*p<0.01 \*\*\* p<0.001

For size at the end of growing season (September) there was a significant difference among river sections, but species and the interaction between species and river section were not significant (Table 2). Atlantic salmon, brown trout, and brook trout were similar in lengths and weights (Table 1, Figure 2). When comparing river sections, upstream fish were shorter and lighter than midstream or downstream (Table 1). The paired Tukey tests showed these results were significant for length (upstream compared to midstream: p<0.001, upstream compared to downstream: p<0.001) and weight (upstream compared to midstream: p<0.001, upstream compared to downstream: p<0.001).

### Hatch date and growth rate

Overall, hatch date for post-emergent fish (June) and the interaction between species and river section and the main effects of river section and species were not significant (Table 2, Figure 3). A Tukey test showed that upstream fish were significantly older than downstream fish in age (p=0.002), but neither was significantly different from midstream (see Table 1 for summary).

**Figure 3.**
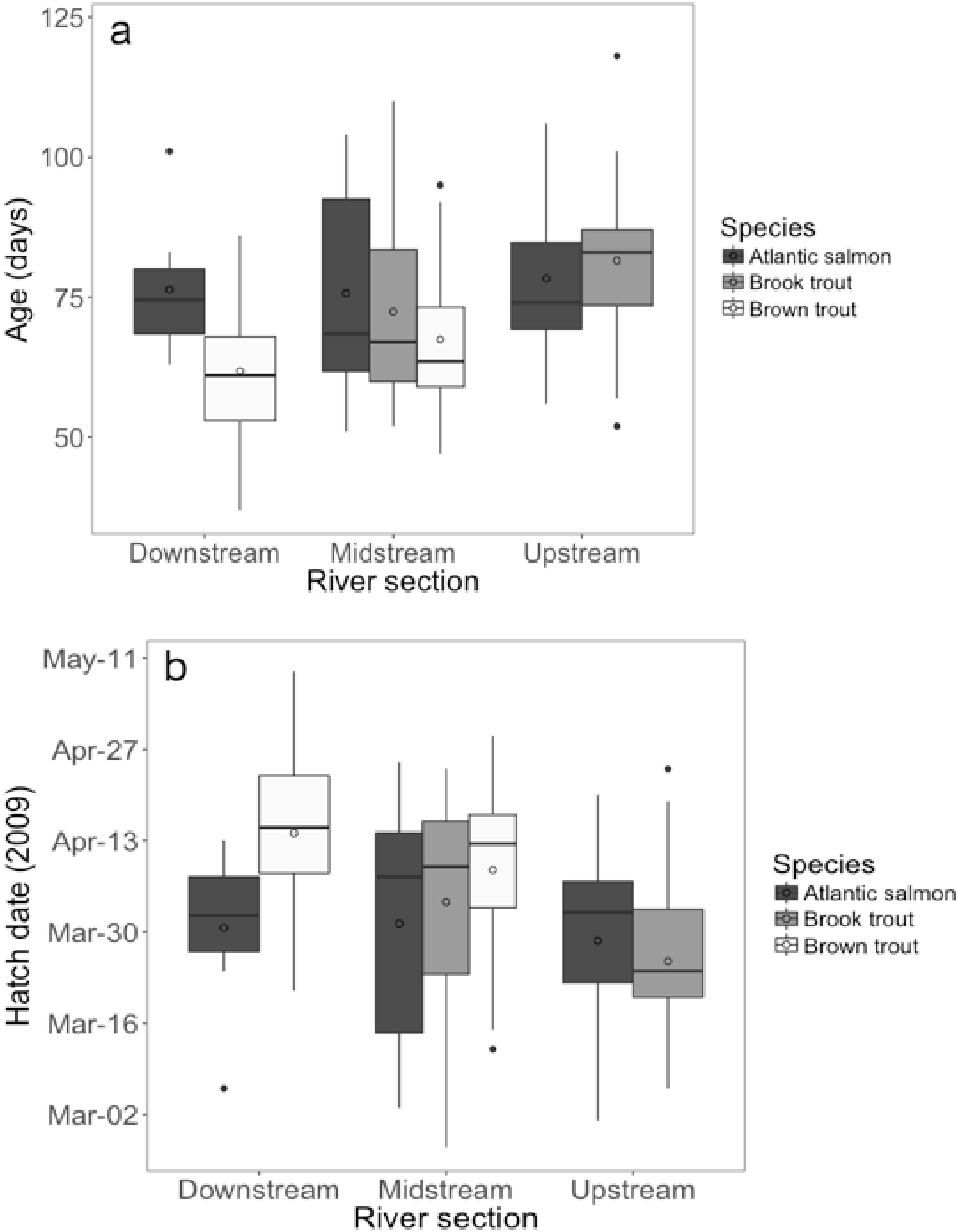
A) Age (corrected to earliest capture date) and B) hatch date within river sections and among species in June. The box plot represents the interquartile range (IQR, 25 and 75%), and the horizontal line represents the median value for fork length. Open circle represents the mean. Whiskers represent the next quartile (1.5 x IQR).

For growth rate in post-emergent fish (June) the interaction between species and river section was not significant, but there was a significant difference in growth rate among river sections and species (Table 2; Figure 2). When we examined species regardless of river section we found that Atlantic salmon grew significantly slower than brown trout (Tukey p=0.004) or brook trout (Tukey p=0.005). We examined river sections regardless of species and found that downstream fish grew faster than fish from midstream (Tukey p=0.047) and upstream sections (Tukey p=0.0004).

### Linear relationships

There was no relationship between body size and age at capture in any of the species when combining river sections or among any of the river sections (Figure 4), which means that in all cases older fish were not larger (See Appendix A1). However, we did determine that the relationship between growth rate and hatch date were correlated for each species when combining river sections and among river sections when combining species (Figure 5). Fish that hatched later grew much faster than those that hatched early, and this relationship was consistent across species and river sections (See Appendix A2).

**Figure 4.**
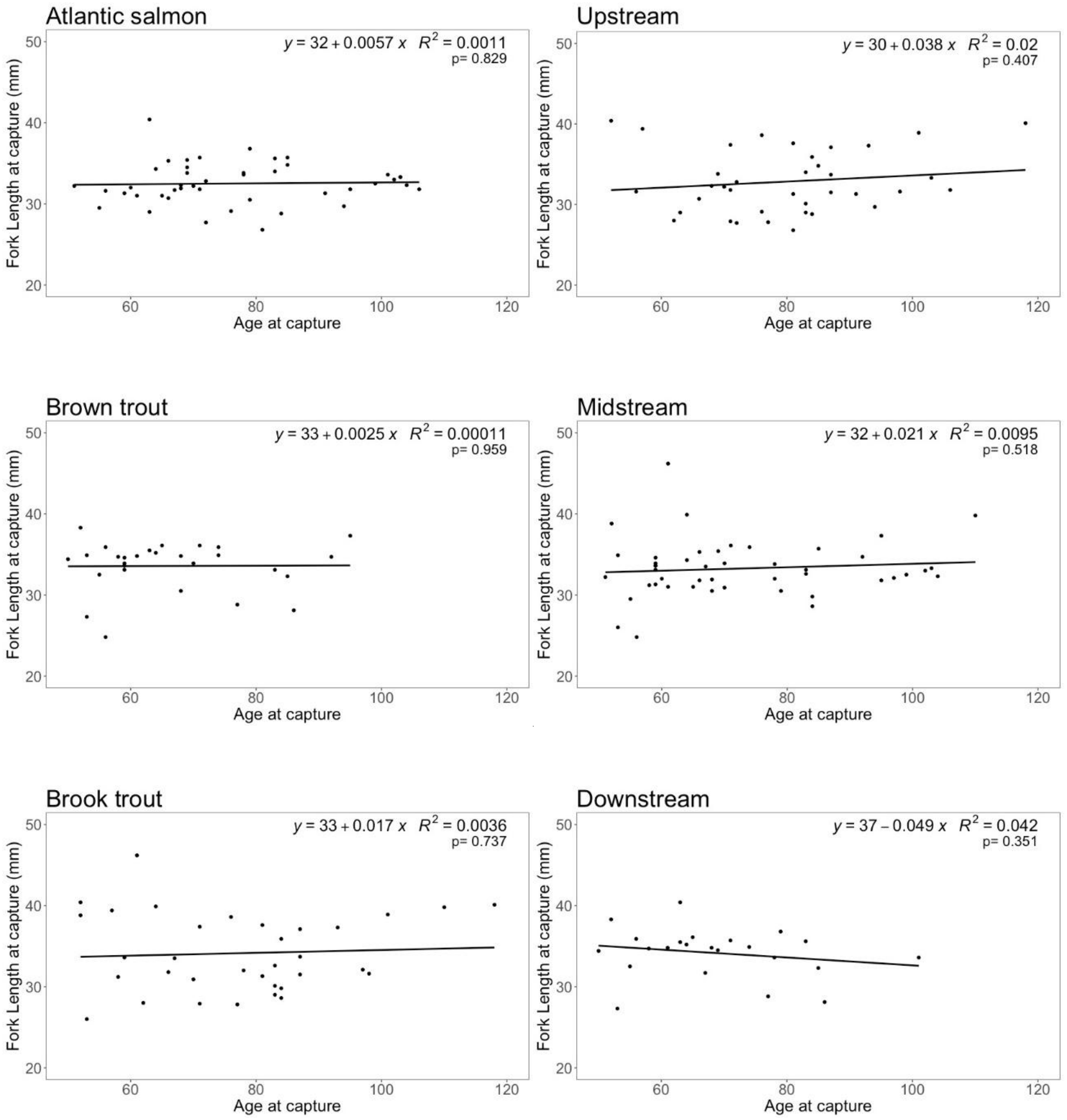
Age (days) and fork length (mm) at capture for Atlantic salmon, brown trout, and brook trout with combined river sections (left), and (right) upstream, midstream and downstream with combined species.

**Figure 5.**
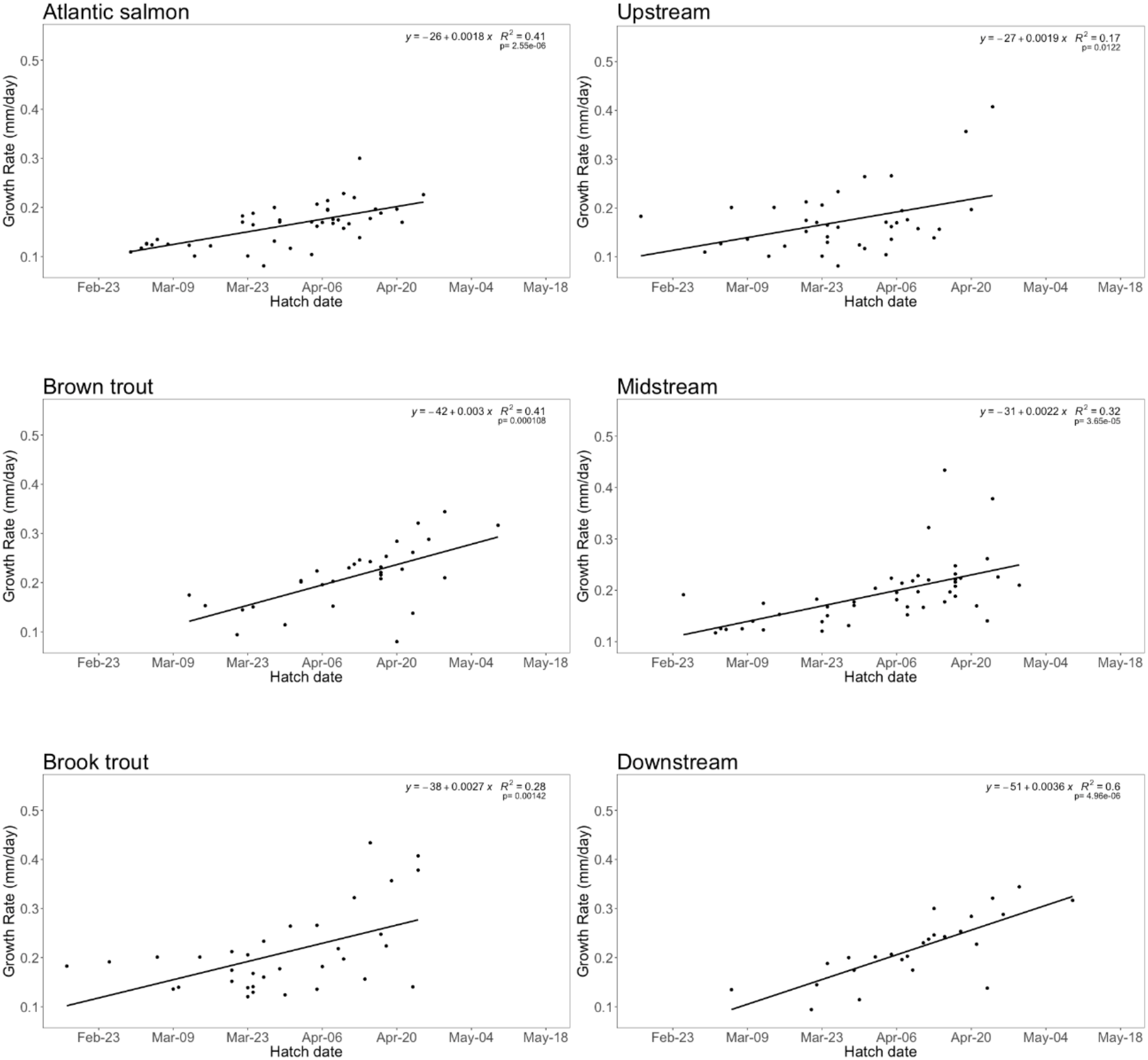
Age (days) and growth rate (mm/day) for Atlantic salmon, brown trout, and brook trout with combined river sections (left), and (right) upstream, midstream and downstream with combined species

## DISCUSSION

Early life history can have lasting impacts on individuals and subsequently affects interactions among species. We compared young of the year brook trout and Atlantic salmon (native species) with brown trout (invasive but naturalized). Our first objective was to test the hypothesis that the magnitude of species differences in hatch time, growth rate and subsequent late spring body size would be greater than within-species intrinsic differences caused by maternal diet variation from freshwater or marine feeding (intrinsic impacts). Previous work has shown that partial migration often occurs in all three of these species and that both forms occur in many populations (Dodson et al., 2013; Hendry et al., 2004). Surprisingly, we found that there was nearly no intra-specific variation in anadromy in fish from our sample site (Renews River) as almost all of the brown trout and Atlantic salmon mothers (>97%) were anadromous, and the majority of the brook trout mothers (78.9%) were residents.

Therefore, we could only test for within-species environmental differences from different parts of the watershed (extrinsic impacts). We determined that species and river section affected body size (length and weight) of post-emergence (June) fish by the end of the growing season (September); there was a significant effect of river section on body size but there was no longer a difference among species. In both June and September, fish were biggest (length and weight) in the downstream section and smallest in the upstream section. This means that river section played a large part in affecting the body size of the juvenile fish, in fact there was more of a difference among river sections than among species. The difference in size was not age-related, downstream fish were bigger because they grew faster, not because they were older, and this extrinsic force was greater than intrinsic differences among species. Perhaps this is unsurprising given that salmonids have a high degree of phenotypic plasticity and are strongly influenced by their environment (Klemetsen, 2013). We suspect that there may be a combination of systematic differences in temperature, quantity and quality of prey, and competition in different sections of the river, which resulted in differences in size. However, we did not install temperature loggers, examine stomach contents, or examine behavioural interactions among fish, which would have allowed us to test for these factors.

Our second objective was to test the prediction that late hatchers would grow faster than early hatchers to compensate for a shorter growing season. We confirmed our prediction for a strong relationship between hatch time and growth rate, in that fish that hatched late grew faster. This pattern held for all species and river sections that we studied; however, we did not have otoliths from all species in all three river sections (no brown trout in the upstream section or brook trout in the downstream section). It is possible that this is evidence of growth compensation in that individuals that are disadvantaged by timing of their parents spawning, or temperature profiles during development may be able to overcome this issue and catch up to individuals in their cohort that hatched at a more optimal time. Age-based growth compensation can be difficult to tease apart from other confounding factors such as growth compensation based on food availability (e.g., Zhu et al. 2003, Carlson, et al. 2004). Therefore, due to the nature of the field data, we do not know if this is true growth compensation, or if it can be explained by differences in temperature at important developmental time points, differences in diet, or differences in hatch characteristics (e.g., such as hatch size). However, this pattern held in previous work when controlling for age and abiotic conditions (Penney et al., 2022), so we have assumed that the relationship would be the same here. Lastly, we do not know if this pattern will continue throughout the whole season and what impact it has on final size at the end of the first growing season.

Brown trout have naturalized in Newfoundland and are spreading west (MacDonald et al., 2024), where they interact and have potential to hybridize with native species (Purchase et al., 2024). In our study, we found that there was a difference in hatch phenology between brown trout and the two native salmonid species, and that Atlantic salmon grew the slowest. Observed declines in brook trout and Atlantic salmon populations in Newfoundland may be at least partially a result of brown trout competition in early life and predation by brown trout adults on juveniles (Lennox et al., 2026; Öhlund et al., 2008; Warner et al., 2015; Westley & Fleming, 2011). It is unclear if the populations in Renews River are stable or if they will continue to decline, and as such we should ensure that they continue to be monitored, especially considering the recent issues with Atlantic salmon declines elsewhere in Newfoundland and Labrador (DFO, 2025). It is clear that extrinsic and intrinsic factors both play a key role in early life history of salmonids particularly through differences in timing.

Early development is a fundamental aspect of life history and has lasting impacts on life time development and future reproductive success (Schlichting & Pigliucci, 1998; Taborsky, 2006). Brown trout, Atlantic salmon, and brook trout all co-occur in some systems, but most studies have focused on interactions between pairs of species. In our study system, we have a geographical area where we can study multi-species interactions, such as competition for redd sites, food and refugia, and trophic interactions between adults and juveniles. Adding to the knowledge of early growth, development, and competitive ability in these populations, can give insight into future salmonid conservation and management.

## Acknowledgements

The authors would like to thank G. Veinott for being instrumental in the conception of this study, T. Chapman for the use of his microscope and camera set up, S.E. Campana for training H.D.P. to read otoliths, M.A. Litt for helping process and photograph the otoliths for aging, and C. Brown, S. Einum, I.A. Fleming, M. Abrams, and T.E. Van Leeuwen for comments on an earlier version of the manuscript. Funding was provided by Memorial University of Newfoundland, Fisheries and Oceans Canada, the Renews River Conservation Association, the Conservation Corps of Newfoundland and Labrador, the Research and Development Corporation of the Government of Newfoundland and Labrador, the Natural Sciences and Engineering Research Council of Canada, and the Canada Foundation for Innovation. H.D.P. was supported by a scholarship from the Natural Sciences and Engineering Research Council of Canada.

## Data availability

Data will be archived on Dryad upon publication.

## *Ethics* (animal use and collection approvals)

Department of Fisheries and Oceans collections permits: NL-749-08, NL-147-09, NL-187-10; Memorial University of Newfoundland Animal care protocol 09-01-CP

Permission to reproduce material from other sources: NA

