## Appendix A for "Impacts of intrinsic, extrinsic, and timing factors on size and growth rates in three sympatric salmonids"

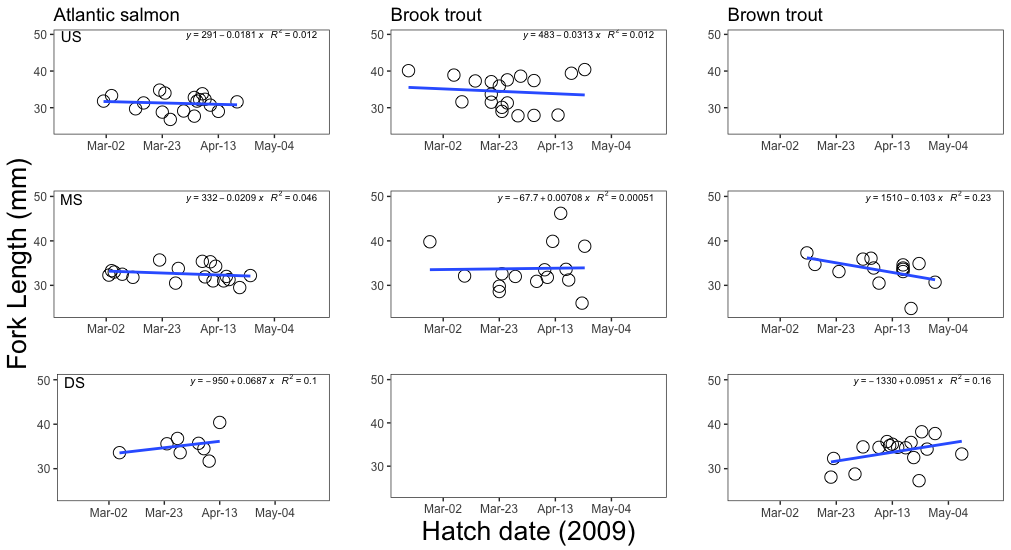

**Figure A1:** Relationships between hatch date and fork length at capture (mm) for Atlantic salmon, brook trout, and brown trout (left to right) for the upstream (US), midstream (MS) and downstream (DS) river sections (top to bottom). Note: there were no brown trout aged from the upstream section and no brook trout aged from the downstream section.

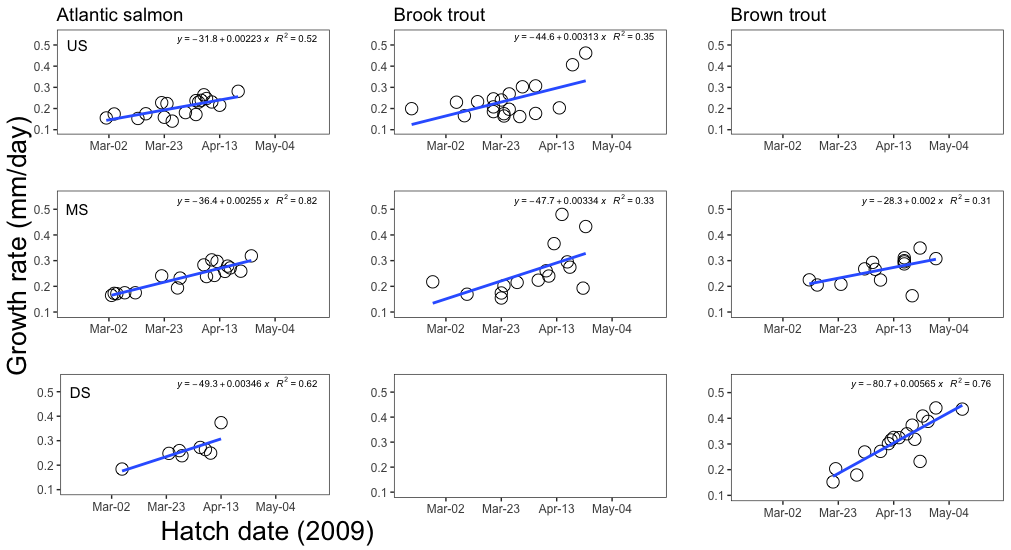

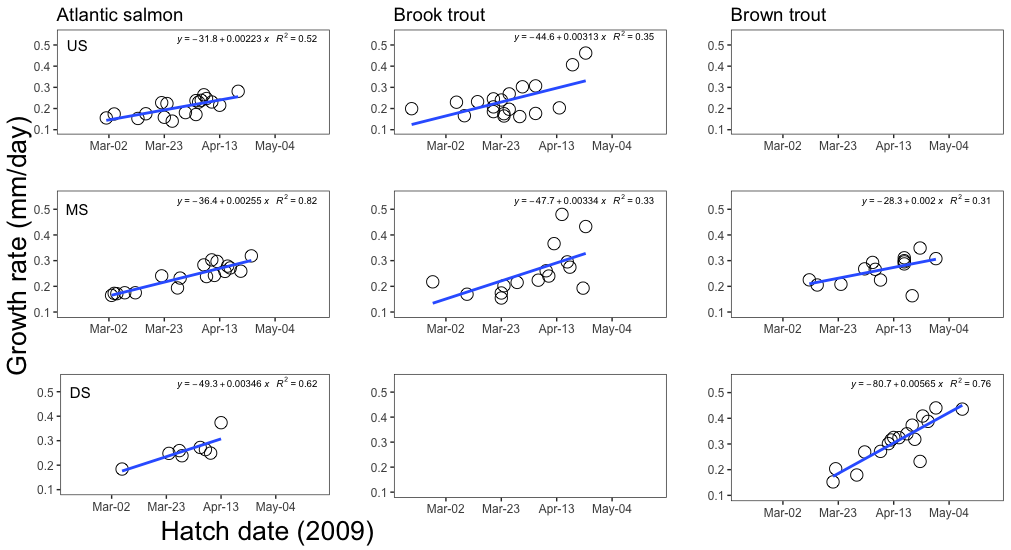

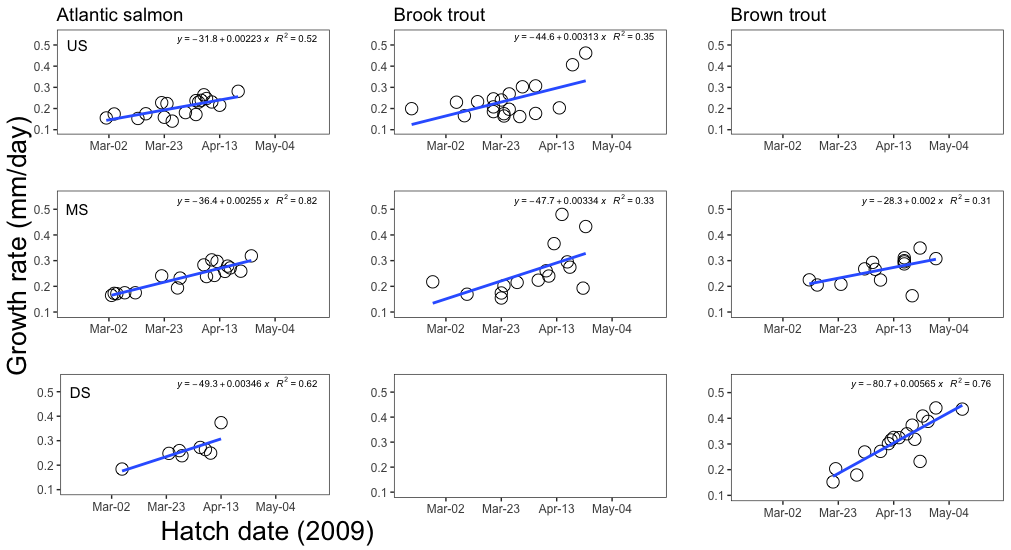

**A2:** Relationships between hatch date and growth rate (mm/day) for Atlantic salmon, brook trout and brown trout (left to right) for the upstream (US), midstream (MS) and downstream (DS) river sections (top to bottom). Note: there were no brown trout aged from the upstream section and no brook trout aged from the downstream section.
